# Co-transplanting murine neutrophil progenitors attenuates neutropenia following hematopoietic stem cell transplantation

**DOI:** 10.64898/2026.12.01.770538

**Authors:** Melanie A. Martinsen, Lillian I. Levin, Sarah E. Dugal, Jacqueline M. Howells, Anandita Basu, Anirudh Udutha, Craig T. Lefort

## Abstract

Hematopoietic stem cell transplantation (HSCT) can be a lifesaving therapy in the treatment of blood cancers as well as non-malignant diseases of red and white blood cells. Prior to transplantation, recipients receive “conditioning” through chemotherapy and/or radiation to ablate their bone marrow. This conditioning is critical to allow for replacement or regeneration of the patient’s bone marrow with the HSCT graft. While conditioning is necessary, it results in a predictable period of severe neutropenia, lasting 2-4 weeks or longer, leaving patients vulnerable to infection. Here, we evaluate an experimental murine neutrophil progenitor (NP) cell therapy that curtails neutropenia and is compatible as a co-transplantation adjunct with HSCT. The NPs are a conditionally-immortalized cell line that has the ability to transiently engraft in the bone marrow of recipient mice and generate mature and fully functional neutrophils within days. Using a mouse model of whole bone marrow transplant following busulfan myeloablative conditioning, we show that NP co-transplantation is compatible with HSCT, without impacting the engraftment of NPs or the long-term chimerism of the HSCT graft. Furthermore, we show that NP co-transplantation can protect against infection following HSCT using a *Staphylococcus aureus* respiratory infection model. We show that mice receiving NP co-transplantion exhibit enhanced bacterial clearance driven by a robust donor-derived neutrophil response at the site of infection. These results suggest that NP co-transplantation can support host defense during the vulnerable window of donor HSCT pre-engraftment. NPs represent a potential cell therapeutic approach that addresses the clinical challenge of HSCT-associated neutropenia, protecting against infection and potentially replacing the need of antimicrobial prophylaxis in the post-transplant setting.

## Introduction

Neutrophils are the most abundant circulating leukocyte in a healthy individual and are the immune system’s first defenders against bacterial and fungal infections. Thus, having too few neutrophils, referred to as neutropenia, places patients at increased risk of infections, where this risk is directly proportional to the depth and duration of neutropenia [1].

Hematopoietic stem cell transplantation (HSCT) is a potentially lifesaving procedure and often the only curative option for a variety of malignant and non-malignant hematological disorders [2]. In HSCT, high dose chemotherapy or radiation, known as conditioning, ablates the bone marrow which then allows for the replacement or regeneration of the patient’s bone marrow with transplanted hematopoietic stem cells (HSCs). Patients who undergo HSCT become severely immunocompromised due to the preparatory myeloablative conditioning which leads to a predictable and severe neutropenia for 2-4 weeks or longer, until the HSCT graft reconstitutes the immune system [3, 4]. During this period, patients must remain hospitalized, and despite common use of antimicrobial prophylaxis during the neutropenic period, infections still frequently occur due to conditioning-induced breakdown of mucosal barriers. These infections are termed “febrile neutropenia” which is a life-threatening complication associated with up to 11% mortality, which can become as high as 50% in the setting of severe sepsis [3]. Furthermore, antimicrobial drug resistance has decreased the efficacy of some of the commonly used drugs for prophylaxis [5].

For patients undergoing autologous HSCT and select patients undergoing allogeneic HSCT, growth factors such as granulocyte colony-stimulating factor (G-CSF) can be used to shorten the duration of severe neutropenia, although with only marginal benefit in reducing time to neutrophil engraftment by 1-2 days [6–8]. Approaches that decrease the period of severe neutropenia and lessen the need for antimicrobial prophylaxis are needed to meet this clinical challenge. In this study, we describe a cell-based therapy that rapidly provides a temporary source of functionally competent neutrophils. Such a therapy may provide an acute and effective host defense against infection to bridge through the pre-engraftment period of HSCT.

The cellular therapy we evaluate is based on a conditionally immortalized murine neutrophil progenitor (NP) cell model that is maintained in a state of perpetual self-renewal through conditional HoxB8 expression [9]. We previously developed murine NPs that have the unique ability to robustly engraft in the bone marrow of naïve mice and rapidly generate mature neutrophils within days and for a period of about two weeks [10]. In unconditioned mice, neutrophils derived from the transplanted donor NPs mature and circulate normally in the peripheral blood, achieving up to 50% chimerism of circulating neutrophils, and are capable of homing to sites of inflammation like the primary host neutrophils. Importantly, NP-derived neutrophils contribute to a competent acute inflammatory response and are functionally equivalent to endogenous neutrophils, both in sterile and infectious inflammation models [10, 11].

We posit that NPs will provide an effective prophylactic cellular therapy for patients with prolonged neutropenia, with HSCT-associated neutropenia being a well-suited proof-of-concept intervention due to the high incidence and predictably long duration of neutropenia. Here, we demonstrate that NPs are compatible for co-transplantation with HSCT using murine models with clinically relevant conditioning regimens. Furthermore, we show that NP co-transplantation with HSCT effectively attenuates conditioning-induced neutropenia and provides host defense during the HSCT pre-engraftment period.

## Materials and Methods

### HoxB8 conditionally-immortalized neutrophil progenitors

HoxB8 conditionally-immortalized neutrophil progenitors (NPs) were generated using a lentivirus-based construct with a tamoxifen-inducible *Hoxb8* oncogene [12] (a gift from Paul Ekert, Murdoch Children’s Research Institute) with a hygromycin resistance cassette, as previously described [10]. Male C57BL/6J mouse bone marrow was aseptically flushed from isolated femurs and tibias through 70-µm nylon filters. Hematopoietic stem and progenitor cells (HSPCs) were enriched using an EasySep Mouse Hematopoietic Progenitor Cell Isolation Kit (Stem Cell Technologies). HSPCs were cultured in IMDM (Gibco) supplemented with 15% fetal bovine serum (FBS, Gemini Bio-Products), 1x penicillin/streptomycin (Gibco), 1x non-essential amino acids (Gibco), with 20 ng/mL each of recombinant murine stem cell factor (SCF), IL-3 and IL-6 (BioLegend) for three days, and then subjected to spin-infection (2000 RPM, 60 min) with HoxB8/hygro lentivirus in the presence of 5 µg/mL polybrene in a 24-well plate. At 24 hours after transduction of HSPCs, cells were reseeded in the progenitor media described below with 200 µg/mL hygromycin (Tocris Bioscience) selection for 6 days.

Two different NP lines were used: a highly-engrafting NP line generated from a C57BL/6J mouse [10], and in other experiments an EGFP-expressing NP cell line derived from that parental line. The EGFP-expressing NP line was generated by lentiviral transduction, using the lentiviral transfer vector pLJM1-EGFP (Addgene plasmid #19319) alongside psPAX2 (Addgene plasmid #12260) and pMD2.G (Addgene plasmid #12259; gifts from Didier Trono) for production of lentivirus via HEK293 packaging cells.

Progenitor cells were cultured in Opti-MEM I reduced serum medium supplemented with: GlutaMax (Gibco), 30 μM beta-mercaptoethanol (Sigma-Aldrich), 10% FBS (Gemini Bio-Products), 1x penicillin/streptomycin (Gibco), 1x non-essential amino acids (Gibco), 50 ng/mL SCF, and 100 nM Z-4-hydroxytamoxifen (Tocris Bioscience). The SCF was generated in-house from a recombinant murine SCF-producing CHO cell line (a gift from Dr. Patrice Dubreuil, Centre de Recherche en Cancérologie de Marseille).

### Animals

These studies were approved by the Brown University Health Animal Welfare Committee (Approval #5011-22 and #5003-25, Office of Laboratory Animal Welfare Assurance A3922-01) and were conducted in accordance with Public Health Service guidelines for animal care and use. Experiments used 8–12-week-old C57BL/6 or CD45.1 (B6.SJL-PtprcaPepcb/BoyJ) mice from The Jackson Laboratory. Each experiment used equal numbers of male and female mice that were age-matched. Mice were housed in temporary plastic caging during chemical hazard and infectious hazard periods. Mice were provided water and standard chow *ad libitum*, supplemented with gel nutrition as needed. Mice were euthanized prior to designated endpoints if they lost >20% of baseline weight, or if they met humane euthanasia criteria.

### Busulfan conditioning

As indicated, mice were conditioned with 40 mg/kg of intraperitoneal (i.p.) busulfan administered as 2 daily doses of 20 mg/kg, as previously described [13]. Working solutions of 1 mg/mL busulfan in 10% DMSO were prepared fresh each day from powder busulfan stock (Sigma Aldrich), and a 10% DMSO solution was used as the vehicle control for unconditioned mice.

For other experiments, as indicated, mice were conditioned with 100 mg/kg of busulfan administered in 5 daily doses of 20 mg/kg i.p.. Pharmaceutical grade 60 mg/10 mL busulfan injection solution (NDC: 71288-0116-11) was diluted fresh daily to working solutions of 0.6 mg/mL busulfan in normal saline, and normal saline was used as the vehicle control in unconditioned mice.

### Preparation and transplantation of whole bone marrow and neutrophil progenitors

Whole bone marrow was harvested from C57BL/6 mice for use as a bone marrow transplant graft (BMT) by isolating and flushing femurs and tibias with room temperature PBS through 70-μm nylon filters, followed by 4 washes with PBS. Cultured NPs were washed 4 times with PBS prior to transplantation. For co-transplant experiments using the non-fluorescent NP line, NPs were additionally stained with Tag-It Violet Cell Proliferation Dye (BioLegend) to distinguish between donor grafts; cells were resuspended in PBS at a concentration of 8×10^8^ cells/mL with 20 μM dye, incubated for 20 minutes at room temperature protected from light, quenched by adding 10 times the original staining volume of PBS with 5% FBS, followed by two more PBS washes. All centrifugation steps were performed at 350 x *g* for 4 minutes. For cell transplantation, CD45.1 mice were anesthetized with 3% isoflurane and received cells (BMT, NP, or BMT+NP) suspended in 200 μL PBS and delivered via retro-orbital injection. Control mice received PBS alone.

### Preparation of Staphylococcus aureus

The USA300 methicillin-resistant *S. aureus* strain was grown overnight in tryptic soy broth (TSB), then diluted 1:50 in fresh TSB broth and grown to log phase. After washing twice with PBS, the colony forming unit (CFU) density of the bacteria was quantified by measuring its optical density at 600 nm (OD600) on a spectrophotometer and titrated to achieve an OD600 of 0.5 (2×10^8^ CFU/mL *S. aureus*). The final preparation in PBS was at a density of 1.2×10^9^ CFU/mL such that each 50 μL used to infect mice contained 6×10^7^ CFU.

### Infection of mice with *Staphylococcus aureus*

Mice were infected with *S. aureus* by oropharyngeal aspiration at 4 days post-transplant. Mice were first anesthetized with 3% isoflurane, then positioned on an upright acrylic board via its front teeth placed on an elastic band stretched horizontally between two posts, mouth held open with tongue held in place using forceps, and nostrils lightly pinched. A 50 μL bolus of *S. aureus* (6×10^7^ CFU) was pipetted to the back of the oral cavity, and the nostrils remained pinched until a full inspiration from the oral passage of the trachea was observed. Following inspiration, the mouse was removed from the board and held upright for 10-20 seconds to allow inhalation of the bacterial bolus into the lower respiratory airspaces of the lung.

### Bronchoalveolar lavage fluid (BALF) collection

Mice were euthanized and underwent bronchoalveolar lavage collection 24 hours post-infection. Mice were pinned supine on a dissection board, and then the neck tissue was dissected to expose the trachea. A catheter (BD Angiocath IV Catheter, 18 GA x 1.88 in) was inserted into the trachea, and then 2 x 1 mL PBS was infused and then withdrawn via syringe and stored on ice until analysis.

### Measurement of *S. aureus* bacterial CFUs

For each BALF sample, undiluted BALF along with 5 serial dilutions were plated onto TSB agar plates (10 μL of each dilution; 2 technical replicate plates per BALF sample). The following day, the number of colonies was counted for each dilution, and the CFU/mL was calculated by averaging the 2 technical replicates for the largest dilution that yielded >4 colonies.

### Analyses of blood, bone marrow, and BALF via flow cytometry

Blood samples were collected via saphenous venipuncture in K3-EDTA tubes (Sarstedt). Peripheral blood granulocyte counts were quantified by complete blood count (CBC) using a HemaTrue Veterinary Hematology Analyzer (Antech/Heska). Briefly, 21 μL of blood collected in K3-EDTA tubes was distributed into EDTA-coated micro-capillary pipettes (Fisher Scientific) and loaded into the Hematrue instrument to be analyzed. At indicated endpoints, blood samples were collected via post-mortem cardiac puncture in K3-EDTA tubes (Sarstedt) and bone marrow was harvested by flushing isolated femurs and tibias (1 leg per mouse) with ice cold PBS containing 1% FBS (FACS buffer) through 70-μm nylon filters. Blood samples underwent red blood cell lysis by adding 25-50 μL of blood to 1mL of RBC Lysis buffer (BioLegend), after which samples were washed with FACS buffer and then resuspended in 100 μL of FACS buffer. For BAL samples (collected as described above), 0.1-1 mL of BALF per sample (volume based on sample cellularity) were spun down and resuspended in 100 μL FACS buffer for flow cytometry preparation. Blood, bone marrow, and BALF samples in FACS buffer were labeled with antibodies as indicated and analyzed by flow cytometry using a MACSQuant Analyzer 10 or MACSQuant Analyzer 16 (Miltenyi). Data analysis was performed using FlowJo software (BD Biosciences).

### Antibodies

Unless otherwise specified, the following antibodies were from BioLegend: anti-CD45.1 (A20), anti-CD45.2 (104), anti-Ly6G (1A8), anti-cKit (2B8), anti-Sca-1 (D7), anti-CD5 (53-7.3), anti-Ly-6G/Ly-6C (RB6-8C5), anti-CD127 (A7R34), anti-CD45R/B220 (RA3-6B2), anti-CD4 (GK1.5), anti-TER-119/Erythroid cells (TER-119), FITC Streptavidin.

### Statistical Analyses

All statistical analyses and data visualizations were performed using Prism 10 (GraphPad). Prior to statistical testing, parametric assumptions (normality and lognormality of data distributions) were formally evaluated using D’Agostino & Pearson, Anderson-Darling, Shapiro-Wilk, and Kolmogorov-Smirnov tests. Homogeneity of variance across treatment groups was assessed using Brown-Forsythe and Bartlett’s tests.

For comparisons limited to two experimental groups, statistical significance was determined using an unpaired Welch’s *t*-test without assuming equal variances. These data are presented as scatter plots with bars representing the group mean ± standard deviation (SD).

For single-variable datasets containing three or more experimental groups, testing pipelines were selected based on distribution parameters. Datasets exhibiting normal distributions with unequal group variances were analyzed using Welch’s one-way analysis of variance (ANOVA) followed by Dunnett’s T3 post-hoc multiple comparisons test, and are presented as scatter plots with bars representing the group mean ± standard deviation (SD). Datasets exhibiting lognormal distributions were analyzed using a lognormal one-way ANOVA without assuming equal variances (Welch’s), followed by Games-Howell’s post-hoc multiple comparisons test, and are presented as individual points in scatter plots with horizontal lines indicating the geometric mean ± 95% confidence interval (CI). Datasets exhibiting significant departures from both normal and lognormal distributions (*p* < 0.05) were evaluated using the non-parametric Kruskal-Wallis test followed by Dunn’s post-hoc multiple comparisons test, and are presented as scatter plots displaying individual data points with the median and interquartile range (IQR).

For experiments evaluating two independent variables (e.g., treatment condition across multiple time points), data were analyzed using a two-way ANOVA followed by Šídák’s multiple comparisons test. Continuous data over time (XY plots with connecting lines) are presented as the group mean ± standard error of the mean (SEM).

For all statistical tests, significance was defined as *p* < 0.05 (\**p* < 0.05, ** *p* < 0.01, \*\*\**p* < 0.001, **** *p* < 0.0001).

## Results

### Neutrophil progenitor engraftment under busulfan conditioning

Busulfan is an alkylating chemotherapeutic agent that efficiently eliminates hematopoietic stem and progenitor cells (HSPCs) and is therefore commonly used for myeloablative conditioning prior to hematopoietic stem cell transplantation (HSCT) [14]. By clearing bone marrow niche space through the depletion of endogenous HSPCs, busulfan conditioning facilitates donor hematopoietic stem cell (HSC) engraftment. While our HoxB8-conditional murine neutrophil progenitors (NPs) efficiently engraft in unconditioned recipient mice [10], it remains unknown whether they utilize overlapping bone marrow niche space with HSPCs under myeloablative conditions. To determine whether busulfan conditioning impacts NP bone marrow engraftment, we evaluated NP engraftment efficiency in busulfan-conditioned versus unconditioned recipients. Mice were treated with busulfan (40 mg/kg) or vehicle control over two days, then transplanted with NPs the following day (Figure 1A). At 7 days post-transplant, there was no significant impact of busulfan conditioning on the number of NP-derived donor cells in the bone marrow compared to unconditioned, vehicle control mice (Figure 1B). Furthermore, there was also no significant difference in the number of total host bone marrow cells at this timepoint (Figure 1C), but there was effective targeted depletion of HSPCs by the busulfan regimen (Supplemental Figure 1). These findings validate successful NP engraftment in busulfan-conditioned mice and demonstrate that busulfan conditioning does not enhance NP engraftment beyond baseline levels observed in unconditioned hosts, suggesting that exogenous NPs may not compete for restricted HSPC niche space during transplantation.

**Figure 1.**
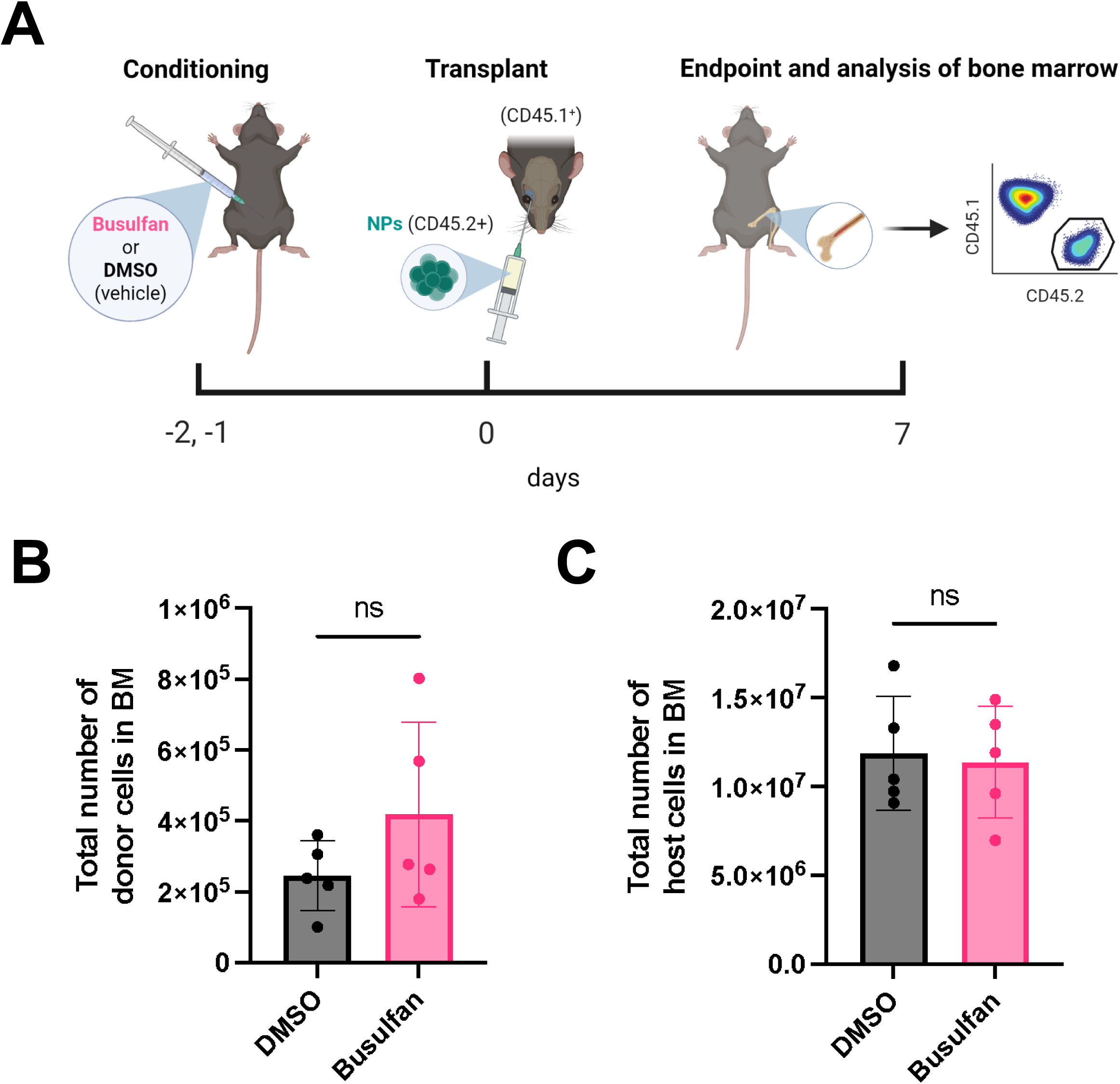
Busulfan conditioning does not impact engraftment of donor NPs. **(A)** Schematic of the experimental design. CD45.1 mice were treated with busulfan (40 mg/kg) or 10% DMSO vehicle control over two days and then received transplantation of 2.5 x 10^7^ NPs. At 7 days post-transplantation, the bone marrow was analyzed by flow cytometry to quantify the total numbers of **(B)** donor-derived cells (CD45.2^+^) and **(C)** host leukocytes (CD45.1^+^). Data were analyzed using an unpaired two-tailed Welch’s t-test.

### Effect of co-transplantation on NP donor engraftment

Following conditioning and HSCT, there is weeks-long “pre-engraftment” period characterized by severe neutropenia before the donor graft begins to reconstitute the myeloid lineages and produce mature neutrophils [15]. NPs offer a potential therapy to bridge this neutropenic gap due to their robust, functional and transient engraftment profile. Due to the withdrawal of HoxB8 induction at the time of transplantation, bone marrow engrafted NPs resume normal myeloid differentiation and rapidly generate mature neutrophils within days and for a period of about two weeks [10]. To determine whether NPs can attenuate the neutropenic window without compromising the performance of either donor graft, we evaluated whether whole bone marrow and NP co-transplantation impacts the engraftment efficiency of each respective donor graft.

We first assessed whether co-transplantation impacts NP engraftment efficiency. Busulfan-conditioned mice were transplanted with either the co-transplant (EGFP-expressing NPs and whole bone marrow transplant [BMT] cells) or individual transplants, then donor fractions in the bone marrow and blood were quantified 7 days post-transplant (Figure 2A). Flow cytometry gating strategies for these experiments are shown in Supplemental Figure 2 and Supplemental Figure 3, respectively. The NP-derived donor fractions in both the bone marrow and blood at 7 days post-transplant were not significantly different between mice that received the co-transplant versus NP transplant alone (Figure 2B, 2C). This indicates that NP engraftment is not hindered when co-transplanted with BMT. Importantly, when assessing overall donor-derived neutrophil fractions in the blood at 7 days post-transplant, only the mice that received NPs, either as an individual transplant or co-transplant, had donor-derived neutrophils in the circulation, whereas the mice that received BMT alone did not yet have any donor-derived neutrophils (Figure 2D). These data show that NP-derived neutrophils are generated and mobilized to the periphery earlier than BMT-derived neutrophils during immune reconstruction, suggesting that NP co-transplantation can bridge the neutropenic gap prior to BMT engraftment.

**Figure 2.**
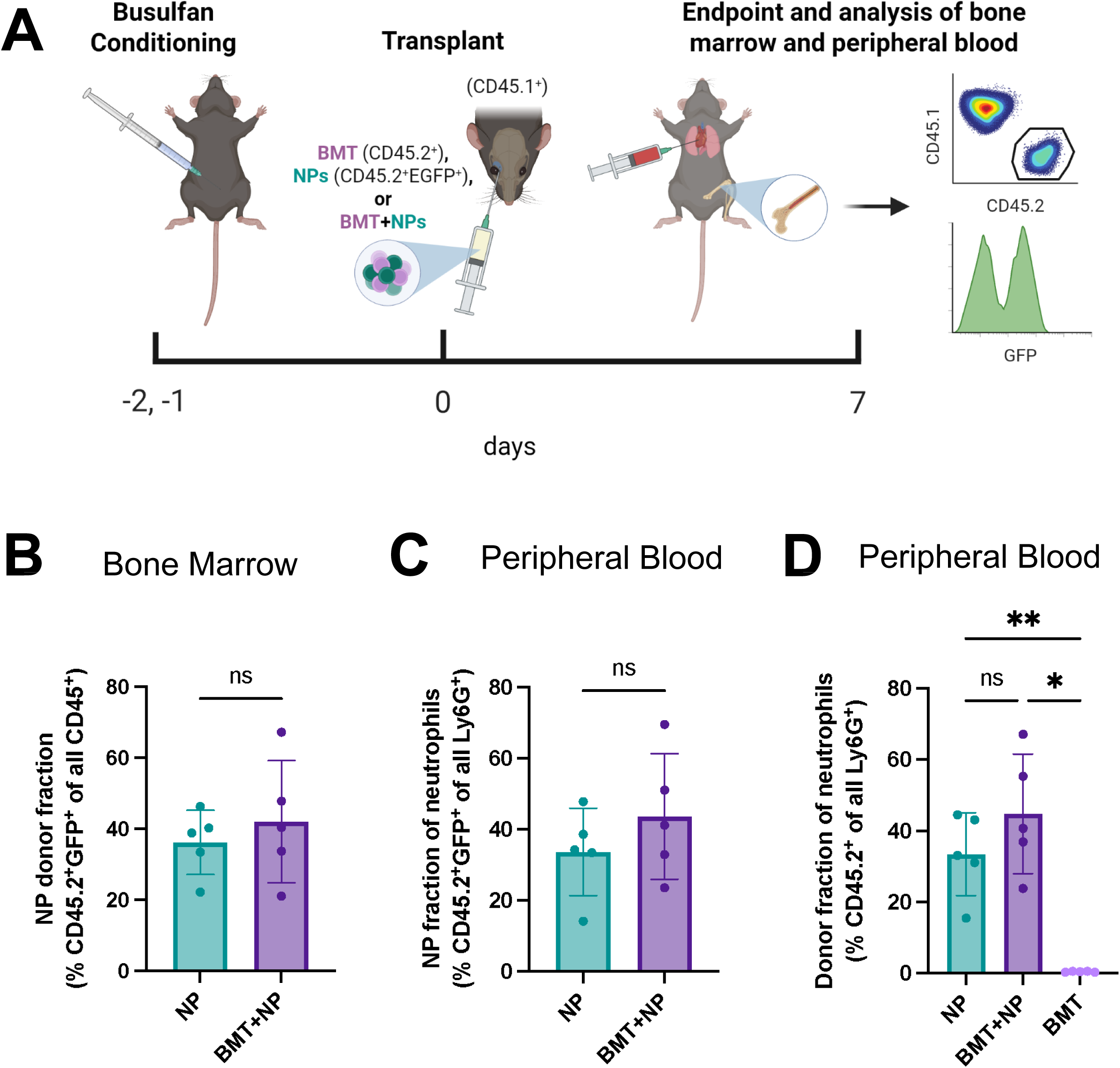
NPs engraft when co-transplanted with BMT. **(A)** Schematic of the experimental design. CD45.1 mice were treated with busulfan (40 mg/kg) over two days and then received transplantation of the co-transplant (2.5 x 10^7^ EGFP-expressing NPs + 0.5 x 10^7^ whole bone marrow cells, BMT) or individual transplants. At 7 days post-transplantation, the bone marrow and peripheral blood were analyzed by flow cytometry to quantify the donor-derived cells. The NP donor-derived (CD45.2^+^EGFP^+^) fraction of all **(B)** CD45^+^ leukocytes in the bone marrow and **(C)** mature Ly6G^+^ neutrophils in the peripheral blood. Data were analyzed using an unpaired two-tailed Welch’s t-test. **(D)** The overall donor-derived (CD45.2^+^) fraction of all mature Ly6G^+^ neutrophils in the peripheral blood. Data were analyzed using a Welch’s one-way ANOVA with Dunnett’s T3 multiple comparisons test. \**p* < 0.05, \*\**p* < 0.01.

### Effect of co-transplantation on HSCT engraftment

Next, we assessed whether co-transplantation impacts engraftment of the BMT graft. Given that NP-derived donor neutrophils egress from the bone marrow after terminal differentiation and donor cells become nearly undetectable in the bone marrow by 14 days post-transplant [10], timepoints beyond this window allow for the selective evaluation of long-term BMT graft chimerism. Busulfan-conditioned mice were transplanted with either BMT and NPs, or BMT alone, then donor fractions in the bone marrow were assessed 28 days post-transplant (Figure 3A; gating strategy shown in Supplemental Figure 2). Additionally, peripheral blood samples were analyzed weekly to assess the kinetics of donor-derived neutrophils in the circulation (gating strategy shown in Supplemental Figure 3). Consistent with our previous experiment, only the NP co-transplanted mice had donor-derived neutrophils in the blood at 1 week post-transplant (Figure 3B), and these donors were all EGFP^+^, indicating that they were derived from transplanted NPs (Supplemental Figure 4). Conversely, the mice receiving BMT only did not exhibit graft-derived neutrophils in the circulation until 2 weeks post-transplant (Figure 3B); at this timepoint, the mice that received NP co-transplant had very few EGFP^+^ donors in the circulation, as expected based on the transience of NP engraftment (Supplemental Figure 4). At 3 and 4 weeks post-transplant, the majority of neutrophils in the circulation were BMT graft-derived, with no significant difference in donor neutrophil chimerism between NP co-transplanted mice versus those receiving BMT only (Figure 3B). Analysis of the bone marrow at 4 weeks post-transplant showed that there was no significant difference in donor chimerism of all leukocytes between the NP co-transplanted mice versus those receiving BMT only (Figure 3C). These data show that NP co-transplantation does not hinder the engraftment or long-term chimerism of the BMT graft, indicating that NPs are compatible for co-transplantation with BMT in busulfan-conditioned mice.

**Figure 3.**
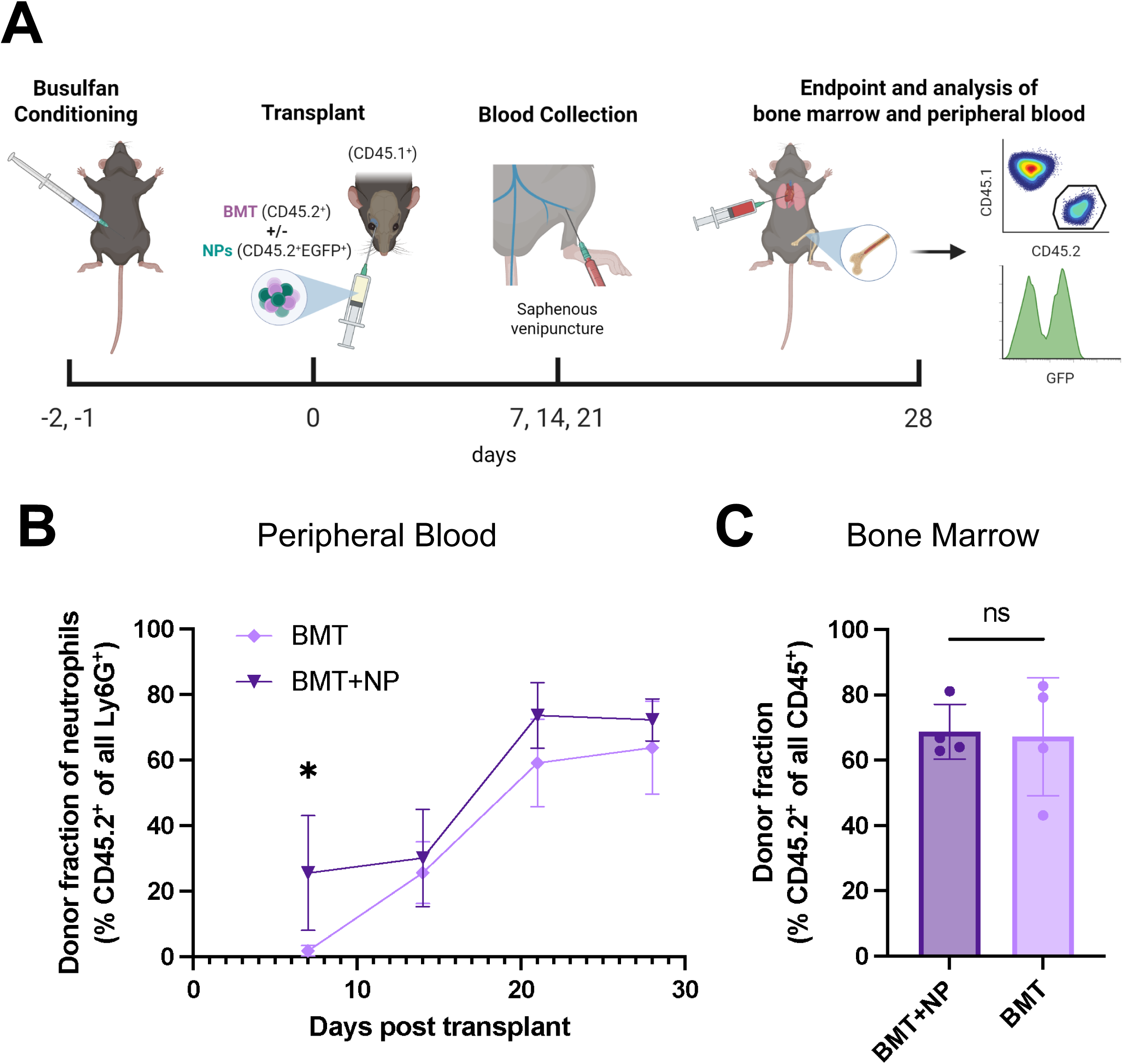
NP co-transplantation does not hinder BMT engraftment or long-term chimerism. **(A)** Schematic of the experimental design. CD45.1 mice were treated with busulfan (40 mg/kg) over two days and then received transplantation of the co-transplant (2.5 x 10^7^ EGFP-expressing NPs + 0.5 x 10^7^ whole bone marrow cells, BMT) or BMT alone. **(B)** Peripheral blood samples were analyzed weekly, up to 28 days post-transplantation, and analyzed by flow cytometry to quantify the donor-derived (CD45.2^+^) fraction of all mature Ly6G^+^ neutrophils. Data were analyzed using a two-way ANOVA with Šídák’s multiple comparisons test. \**p* < 0.05. **(C)** The overall donor-derived (CD45.2^+^) fraction of all CD45^+^ leukocytes in the bone marrow at 28 days post-transplant. Data were analyzed using an unpaired two-tailed Welch’s t-test.

### Effect of neutrophil progenitor co-transplantation on susceptibility to *S. aureus* respiratory infection

Infections are a leading cause of HSCT-related mortality, particularly during the period of profound neutropenia following conditioning and before the donor cells have engrafted and begin producing mature and functional cells. [16]. To evaluate the efficacy of NP co-transplantation to protect against infection following BMT, busulfan-conditioned mice were challenged with *Staphylococcus aureus* respiratory infection 4 days post-transplant, then bronchoalveolar lavage fluid (BALF) was collected 1-day post-infection to measure bacterial burden and neutrophil recruitment (Figure 4A). In previous experiments, we utilized a moderate busulfan dose that did not result in severe, prolonged neutropenia. To model the severe conditioning-induced neutropenia observed in human patients that increases susceptibility to infection, we administered a 100 mg/kg busulfan conditioning regimen split across five days, which produced severe, long-lasting neutropenia compared to unconditioned, vehicle-treated controls (Figure 4B). Unconditioned mice (UC) with an intact immune system and busulfan-conditioned mice that did not receive any transplant (No Tx) were infected as experimental control groups to gauge maximum and minimum bacterial clearance, respectively. The experimental groups included busulfan-conditioned mice that received either whole bone marrow alone (BMT) or bone marrow and NP co-transplantation (BMT+NP). Quantification of *S. aureus* CFUs in the BALF show that, as compared to UC control mice, bacterial clearance is compromised in No Tx mice and those that received BMT only (Figure 4C). By contrast, mice that received NP co-transplantation with BMT had enhanced bacterial clearance compared to No Tx mice and had a bacterial burden not significantly different from UC intact immune mice (Figure 4C). It should be noted that a total of 5 mice expired prior to the endpoint analysis (2 No Tx, 2 BMT, 1 BMT+NP), which may have led to survival bias within these data. Ultimately, these data suggest that NP co-transplantation with BMT improves clearance of acute *S. aureus* lung infection.

**Figure 4.**
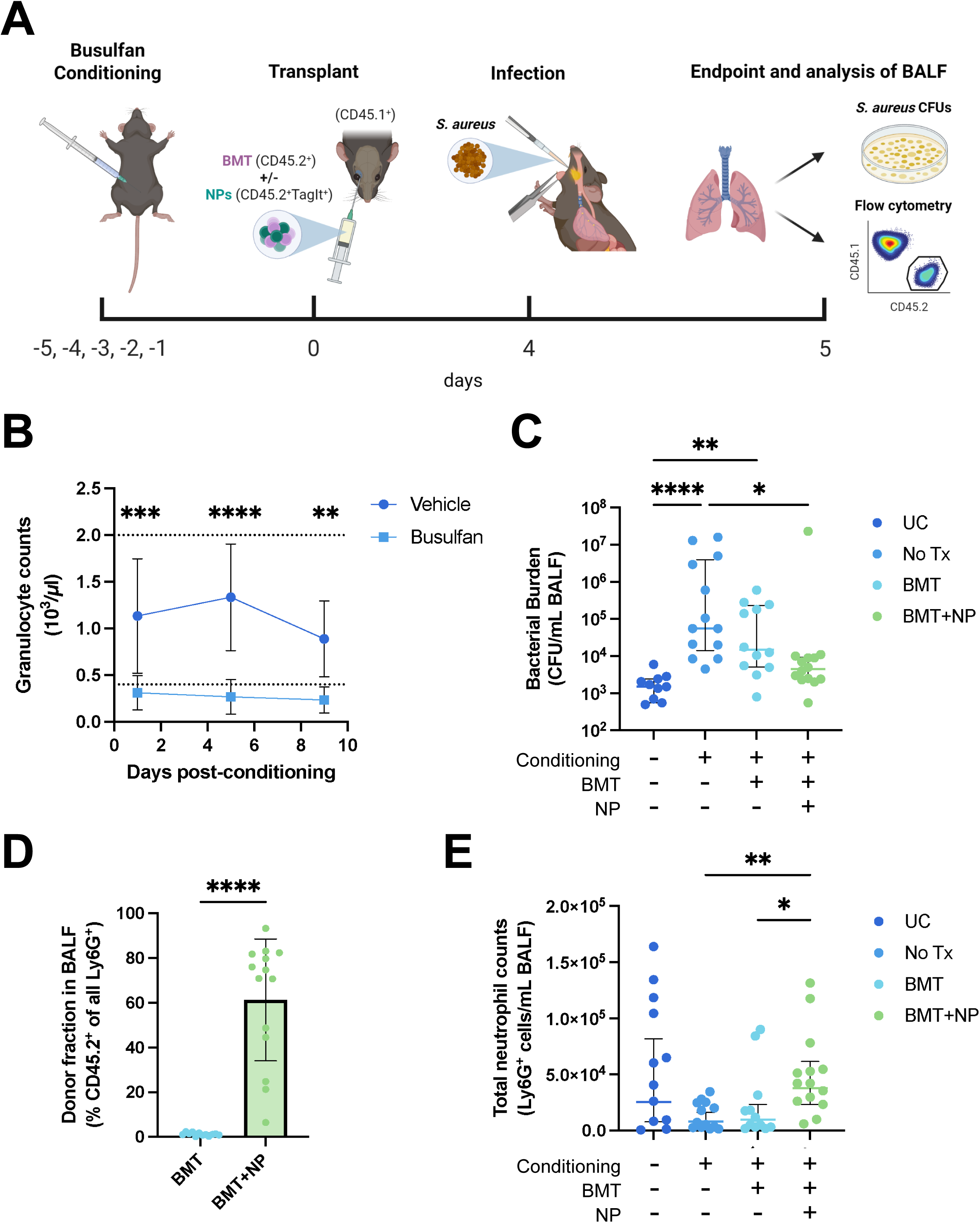
NP co-transplantation improves clearance of *S. aureus* respiratory infection. **(A)** Schematic of the experimental design. CD45.1 mice were treated with busulfan (100 mg/kg) over five days and then received transplantation of the co-transplant (5 x 10^7^ Tag-It Violet-stained NPs + 0.5 x 10^7^ whole bone marrow cells, BMT) or BMT alone. At 4 days post-transplantation, mice were infected with *S. aureus* (6 x 10^7^ CFU) by oropharyngeal aspiration. Bronchoalveolar lavage fluid (BALF) was collected 1 day post-infection to measure bacterial burden and neutrophil recruitment. **(B)** Evaluation of peripheral blood granulocyte counts determined via CBC in mice treated with 100 mg/kg busulfan vs PBS vehicle control mice at 1-, 5-, and 9-days post-conditioning. Data were analyzed using a two-way ANOVA with Šídák’s multiple comparisons test. \*\**p* < 0.01, \*\*\**p* < 0.001, \*\*\*\**p* < 0.0001. **(C)** *S. aureus* CFUs in the BALF 1 day post-infection of unconditioned mice (UC), busulfan-conditioned mice that did not receive transplant (No Tx), and busulfan-conditioned mice that received either BMT alone or the co-transplant (BMT+NP). Data were analyzed using a Kruskal-Wallis test with Dunn’s multiple comparisons test. \**p* < 0.05, \*\**p* < 0.01, \*\*\*\**p* < 0.0001. **(D)** The overall donor-derived (CD45.2^+^) fraction of all mature Ly6G^+^ neutrophils in the BALF of mice that received BMT vs BMT+NP at 1 day post-infection. Data were analyzed using an unpaired two-tailed Welch’s t-test. \*\*\*\**p* < 0.0001. **(E)** The total Ly6G^+^ neutrophil counts in the BALF of UC, No Tx, BMT, and BMT+NP groups at 1 day post-infection. Data were analyzed using a lognormal Welch’s one-way ANOVA with Games-Howell’s multiple comparisons test. \**p* < 0.05, \*\**p* < 0.01.

In these same experiments, the BALF collected 1 day post-infection was analyzed via flow cytometry to quantify donor-derived neutrophil recruitment (gating strategy shown in Supplemental Figure 5). Mice that received NP co-transplantation had a robust donor-derived neutrophil response, often outnumbering endogenous neutrophils in the lung airspaces at 1 day post-infection, whereas mice that received BMT only lacked donor-derived neutrophils at the site of infection (Figure 4D). The total neutrophil counts in the BALF were also quantified to assess overall neutrophil recruitment across all treatment groups. Busulfan-conditioned and infected mice that received NP co-transplantation had a significantly higher number of neutrophils in the BALF compared to mice that received BMT alone or No Tx, and had neutrophils that were not significantly different in number from UC intact immune mice (Figure 4E; gating strategy shown in Supplemental Figure 6). Together, these data demonstrate that NP-derived neutrophils are recruited to the lung and drive clearance of *S. aureus*, confirming that NP co-transplantation can mediate host defense during the HSCT pre-engraftment period.

## Discussion

In these studies, we assessed the feasibility and efficacy of co-transplanting NPs with HSCT to attenuate the neutropenic period and boost host defense following myelotoxic conditioning. We utilized a clinically relevant murine model of busulfan chemotherapy conditioning which targets HSPCs, and optimized the dose to reflect the severe, long-lasting neutropenia seen in human HSCT patients. We observed that peak NP-derived donor chimerism is not altered by busulfan pre-conditioning, which validates successful transient engraftment of NPs in busulfan-conditioned hosts and supports recent findings that endogenous granulocyte progenitors may occupy a distinct niche space in the bone marrow compared to HSPCs [17]. We showed that NPs are compatible for co-transplantation with HSCT, without impacting the robust transient engraftment of NPs or long-term chimerism of the HSCT graft. Importantly, NP-derived neutrophils appeared in the peripheral blood earlier than neutrophils derived from the whole bone marrow graft during immune reconstruction. At 7 days post-transplantation, NP co-transplanted mice had substantial donor-derived neutrophils in the circulation, whereas mice that received BMT alone were still in the pre-engraftment phase until 14 days post-transplant. Finally, using a *S. aureus* respiratory infection model, we showed that co-transplanting NPs with BMT enhances bacterial clearance via NP-derived neutrophil recruitment to the site of infection. Together, these data suggest that NP co-transplantation can bridge the post-conditioning neutropenic gap and mediate host defense during the HSCT pre-engraftment period.

Using an adjunctive cellular therapeutic to bridge the neutropenic period following myeloablative conditioning has been an appealing concept. In current clinical practice, granulocyte transfusions (GTX) are considered for severely neutropenic patients with evidence of bacterial or fungal infection that are unresponsive to antimicrobial treatments [18]. GTX is not indicated for infection prophylaxis given the practical challenges of collection and transfusion coupled with the lack of overall survival benefit shown in clinical trials and the potential adverse effects which can include pulmonary reactions, transfusion-associated graft-vs-host disease, alloimmunization, and infection [18]. While GTX studies have demonstrated that large numbers of allogeneic myeloid cells can be safely transfused, the efficacy of GTX has yet to be proven in clinical trials [19]. Furthermore, GTX therapy presents major technical limitations given that mature granulocytes cannot be cryopreserved and need to be transfused frequently due to the short granulocyte lifespan.

Given the limitations of GTX, more recent studies have assessed the efficacy of transfusable myeloid progenitors as an adjunctive, prophylactic therapy to prevent infection. Other preclinical studies in mice have investigated co-transplanting an enriched population of murine common myeloid progenitors (CMPs) and granulocyte-monocyte progenitors (GMPs) with hematopoietic stem cells (HSCs) following total-body irradiation or transplantation of only CMPs and GMPs following chemotherapy. These CMP/GMP co-transplantation interventions improved survival in mice from otherwise lethal infections when challenged 7 days post-transplant though did not show a survival benefit with infectious challenge prior to 7 days [20–22]. Romyelocel-L is an experimental human allogeneic myeloid progenitor cell product based on these preclinical studies that is currently under investigation. Phase II trials showed Romyelocel-L plus granulocyte colony-stimulating factor (G-CSF) decreased infections in days 15 to 28 following myeloablative induction therapy for treatment of acute myeloid leukemia compared to G-CSF alone [23]. Another cellular therapy, Omisirge (Omidubicel), was recently approved by the FDA as an umbilical cord blood product that is pre-treated with nicotinamide to accelerate the recovery of neutrophils. Omisirge was shown to hasten neutrophil recovery with a median of 12 days following treatment compared with 22 days for normal cord blood transplantation [24].

While the above therapies provide proof-of-concept for shortening the neutropenic period using a cellular therapy, our NP cells replenish circulating mature neutrophils more rapidly – within 4 days in the presence of infectious stimuli, as demonstrated here. Furthermore, Romyelocel-L and Omisirge are both designed as one-time therapies. While Romyelocel-L is intended as a universal, allogeneic myeloid progenitor cell therapy, trials reported patients with pre-existing alloreactive antibodies and others who developed antibodies during treatment, which could be due to lack of human leukocyte antigen (HLA) matching between the Romyelocel-L product and recipients [23]. Thus, repeated infusion of this product could pose risk for alloimmune transfusion reactions [25]. A unique strength of the HoxB8-conditional NP system is their genetic tractability and thus their potential to be genetically engineered to optimize their function. Future studies could explore genetically engineering NPs to decrease their immunogenicity, as has been demonstrated in other cell types [26–28], to minimize alloimmune sensitization and allow for repeated infusion of NPs. Lastly, both above therapies are designed for treating neutropenia in the setting of intense myeloablative conditioning, while the NPs used here have the novel ability to engraft in the unconditioned host [10]. For future translation, this greatly expands the therapeutic potential of NPs for applications with reduced intensity conditioning regimens, as well as for non-myeloablative causes of neutropenia and neutrophil dysfunction [29], as demonstrated by our recent work using NPs as a cell therapy to rescue mice with chronic granulomatous disease from lethal *S. aureus* lung infection [11].

There remain some limitations; while mobilized peripheral blood CD34+ cells are the most common source of stem cells for HSCT in current clinical practice, we utilized bone marrow from donor mice which is the standard for small animal models [30]. Furthermore, we chose to transplant whole bone marrow instead of isolating HSCs as this is commonly used in syngeneic murine models of HSCT [31, 32] and with the intention of maximizing cellular viability of transplanted cells. The transplantation of whole bone marrow in our study, as opposed to isolated HSCs, opens the possibility of multipotent and oligopotent HSPCs to traffic and engraft in the bone marrow of recipient mice. In the context of our co-transplantation compatibility studies, we believe this adds to potential competition for niche space in the bone marrow and further proves the compatibility of NPs with HSCT grafts.

With regards to our infection studies, the attrition of 5 mice prior to the endpoint (2 No Tx, 2 BMT, 1 BMT+NP) may have contributed to survival bias, as mice that expired prematurely likely had high bacterial burdens that could not be included in the data presented. Of the mice that survived 24 hours post-infection, there was a high variability of CFU counts and total neutrophil counts in the lung. This variability could be attributed to technical variation in infectious bolus administration, variable levels of chemotherapy-induced neutropenia, or due to biological variation and differing kinetics of infection clearance. Moreover, we chose the *S. aureus* pulmonary infection model as it is a common type of infection following HSCT [33]. While we hypothesize that the benefits of NP co-transplantation would be applicable to other bacterial and fungal infection types that rely on neutrophil recruitment for clearance, future studies could assess other infection models. Lastly, the HoxB8-conditional immortalization of NPs has thus far only been successful in murine cell models. However, a recent study developed defined culture conditions to enable long-term expansion and genetic engineering of murine and human GMPs for use as a cellular immunotherapy [34]. While this is an important advance for the field, future studies are still needed to develop human conditionally-immortalized NPs with robust engraftment in the presence and/or absence of intensive radiation conditioning, as seen in our murine NPs, to bring this cell therapy closer to clinical development.

In conclusion, our studies represent the first preclinical evaluation of HoxB8-conditional NPs as a cellular therapy to attenuate neutropenia in the setting of HSCT. We have shown that NPs are compatible for co-transplantation with HSCT using a clinically relevant chemotherapy conditioning regimen, can bridge the chemotherapy-induced neutropenic gap prior to HSCT engraftment, and improve bacterial infection clearance during this vulnerable period. With further development and translation, NPs possess strong therapeutic potential as a universal, “off-the-shelf” cell product, as they can be cryopreserved, maintained, and rapidly expanded *in vitro* for transplantation. Furthermore, their genetic tractability under HoxB8 control can be leveraged to engineer NPs for enhanced functional capabilities, adapting genetic enhancement strategies previously only feasible in longer-lived adoptive cell therapies, such as CAR T-cells. Successful development of this cellular therapy has the potential to significantly reduce febrile neutropenia and infections in patients receiving HSCT.

## Author Contribution Statements

M.A.M.: Designing and conducting experiments, analyzing data, and writing the manuscript.

L.L.: Assisting with experiments.

S.D.: Assisting with experiments.

J.H.: Designing and conducting experiments, and analyzing data.

A.B.: Assisting with experiments.

A.U.: Assisting with experiments.

C.T.L.: Supervising the project, designing experiments, analyzing data, editing the manuscript.

## Acknowledgements

We would like to thank those that provided resources used in these studies, including Patrice Dubreuil (SCF-producing CHO cells), Paul Ekert (inducible HoxB8 plasmid) and Gerard Nau (strain of *S. aureus* USA300). We would like to thank David Sykes for helpful feedback on the draft manuscript. Schematic diagrams were created using BioRender. All data will be made available upon reasonable request.

## Abbreviations

BALF: bronchoalveolar lavage fluid
BM: bone marrow
BMT: bone marrow transplant
CAR: chimeric antigen receptor
CBC: complete blood count
CFU: colony-forming unit
CMP: common myeloid progenitor
DMSO: dimethyl sulfoxide
EGFP: enhanced green fluorescent protein
FACS: fluorescence-activated cell sorting
FBS: fetal bovine serum
G-CSF: granulocyte colony-stimulating factor
GMP: granulocyte-monocyte progenitor
GTX: granulocyte transfusion
HLA: human leukocyte antigen
HSC: hematopoietic stem cell
HSCT: hematopoietic stem cell transplantation
HSPC: hematopoietic stem/progenitor cell
No Tx: no transplant
NP: neutrophil progenitor
OD: optical density
PBS: phosphate-buffered saline
RBC: red blood cell
SCF: stem cell factor
TSB: tryptic soy broth
UC: unconditioned

