## Supplemental Information for "Co-transplanting murine neutrophil progenitors attenuates neutropenia following hematopoietic stem cell transplantation"

All materials and methods are reported in the main manuscript

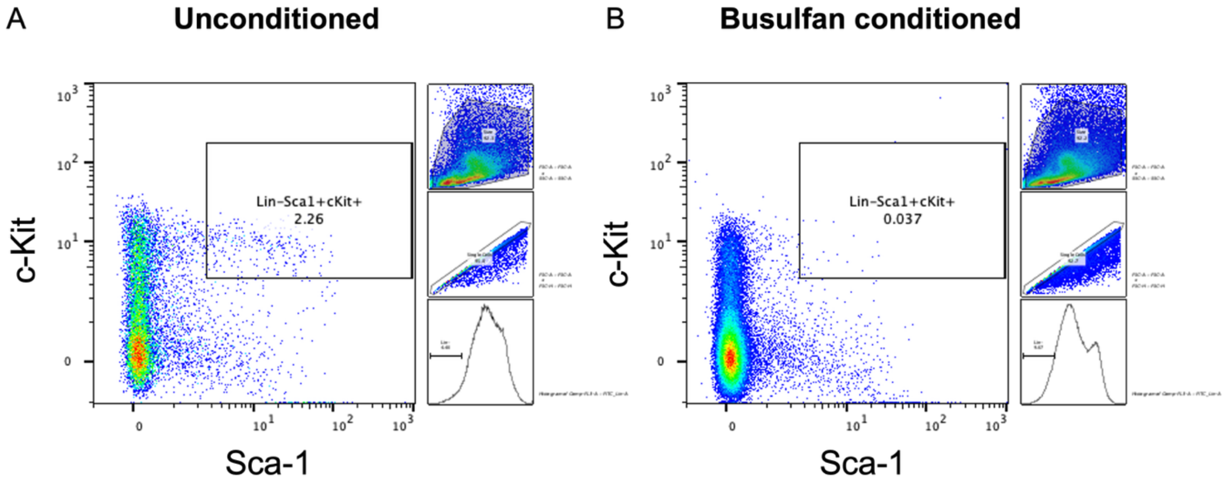


**Supplemental Figure 1. Analysis of HSPCs in unconditioned vs busulfan conditioned mice.** Representative FACS plots showing the frequency of HSPCs ($Lin^{-}$c-$Kit^{+}$Sca-$1^{+}$) in the bone marrow of mice 7 days following treatment with: (A) 10% DMSO/PBS (vehicle control), or (B) 40 mg/kg busulfan.

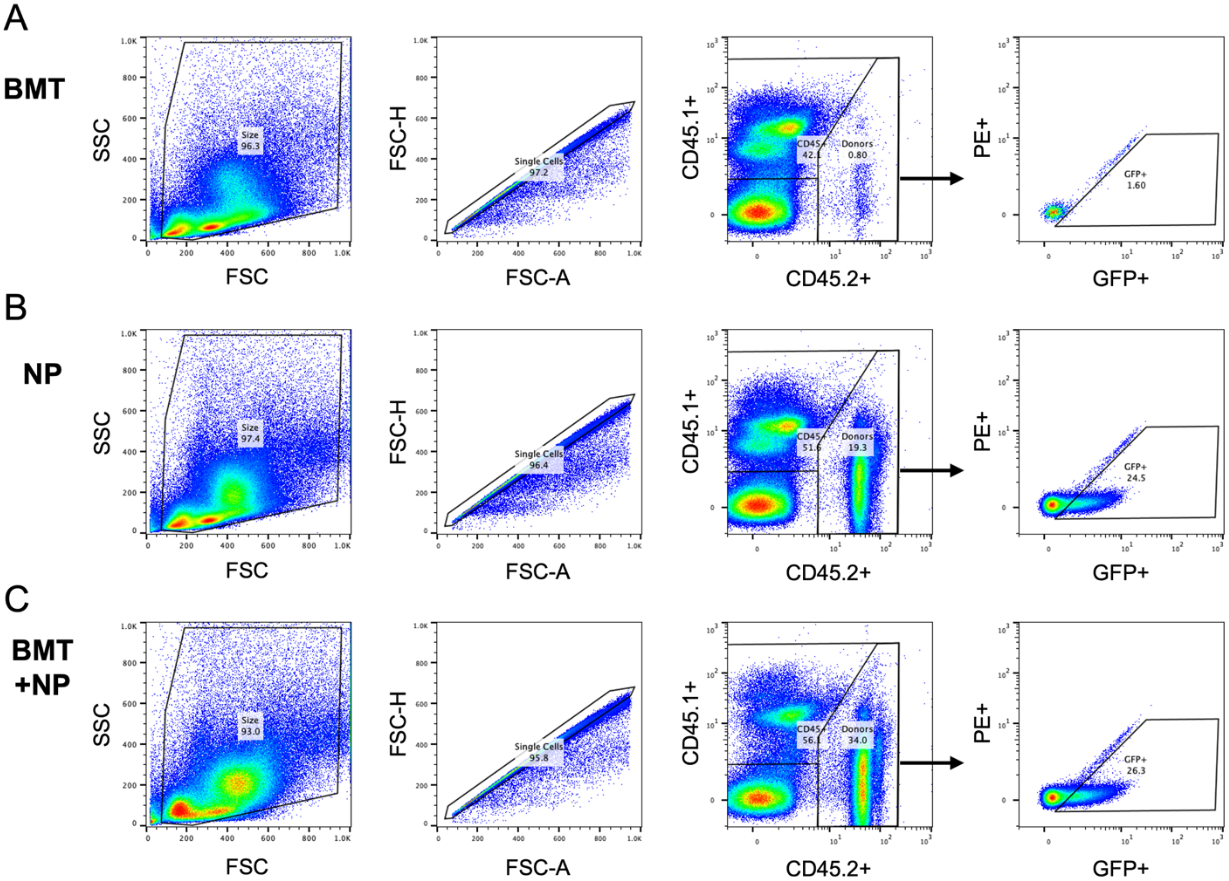


**Supplemental Figure 2. Donor cell gating strategy for analysis of <u>bone marrow</u> of busulfan-conditioned mice.** Representative FACS plots of bone marrow samples showing the gating strategy to identify donor cells derived from BMT grafts ($CD45.2^+GFP^-$) and EGFP-expressing NP grafts ($CD45.2^+GFP^+$) in busulfan-conditioned mice 7 days following transplantation of: (A) BMT only, (B) NP only, and (C) BMT+NP (co-transplant). For each panel, the gating order is from left to right, with subsequent plots only including events from the prior indicated gate. Note: EGFP-expressing NP line had ~25% GFP positivity in the bone marrow (average of 23.7%), as demonstrated in panel B, so final $CD45.2^+GFP^+$ NP-derived donor fractions were extrapolated accordingly and are concordant with NP only $CD45.2^+$ donor fractions in the bone marrow.

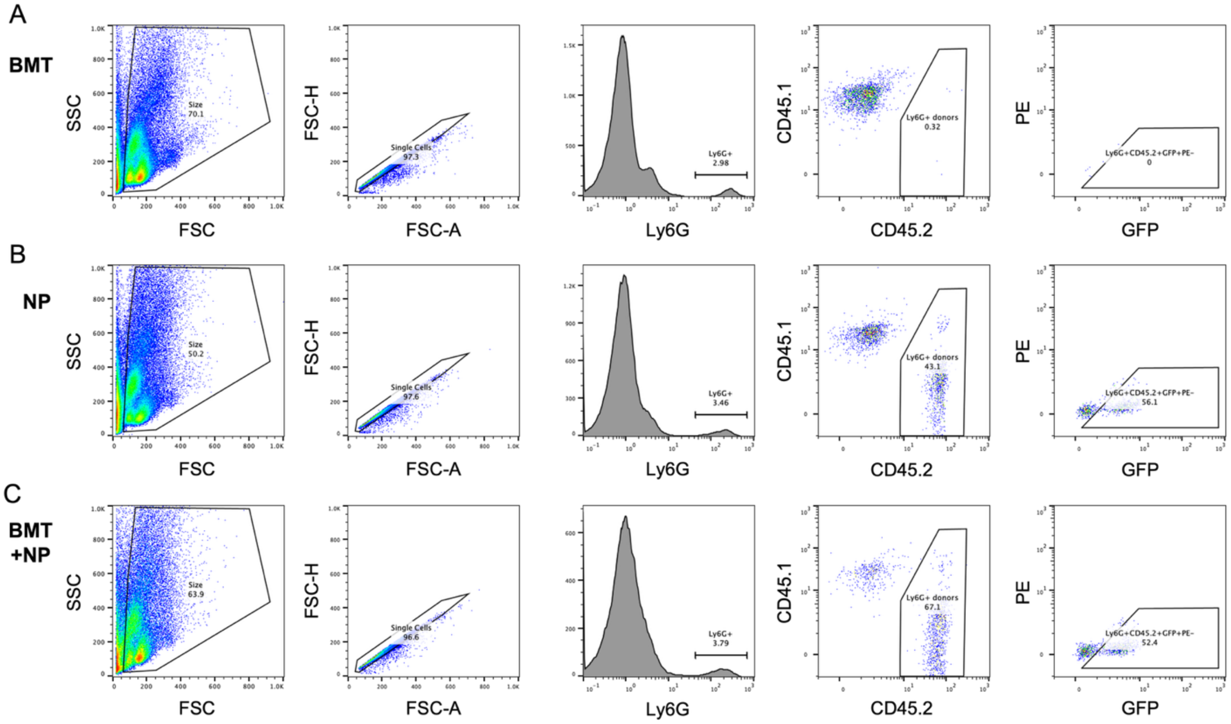


**Supplemental Figure 3. Donor-derived neutrophil gating strategy for analysis of peripheral blood of busulfan-conditioned mice.** Representative FACS plots of peripheral blood samples showing the gating strategy to identify donor neutrophils derived from BMT grafts ($Ly6G^{+}CD45.2^{+}GFP^{-}$) and EGFP-expressing NP grafts ($Ly6G^{+}CD45.2^{+}GFP^{+}$) in busulfan-conditioned mice 7 days following transplantation of: (A) BMT only, (B) NP only, and (C) BMT+NP (co-transplant). For each panel, the gating order is from left to right, with subsequent plots only including events from the prior indicated gate. Note: EGFP-expressing NP line had ~50% GFP positivity in the peripheral blood (average of 50.5%), as demonstrated in panel B, so final $CD45.2^{+}GFP^{+}$ NP-derived neutrophil fractions were extrapolated accordingly and are concordant with NP only $CD45.2^{+}$ donor fractions in peripheral blood.

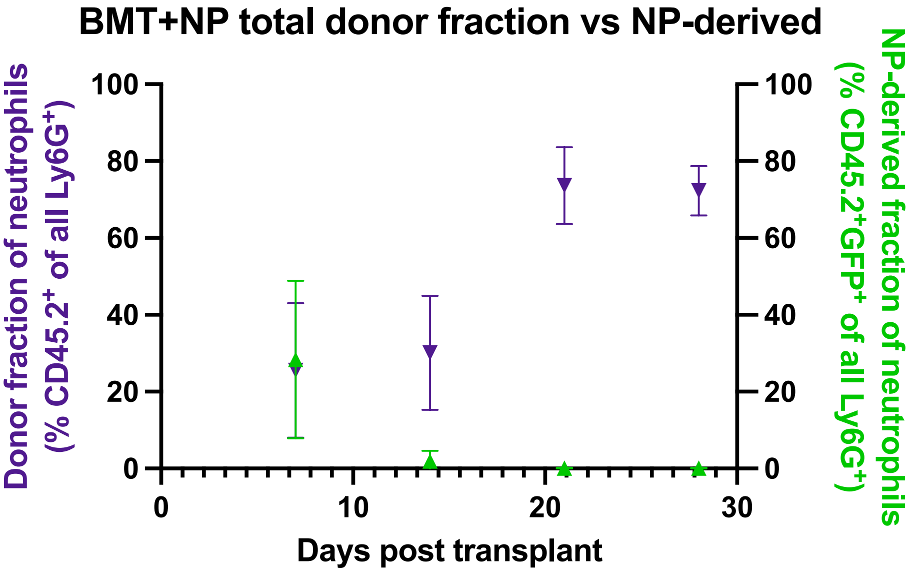


**Supplemental Figure 4. Co-transplanted EGFP-expressing NPs comprise the donor-derived neutrophil fraction at 1 week post-transplant and are nearly undetectable beyond 2 weeks post-transplant.** This is extended data from the BMT+NP experimental group displayed in Figure 3B. CD45.1 mice were treated with busulfan (40 mg/kg) over two days and then received transplantation of the co-transplant ($2.5 \times 10^7$ EGFP-expressing NPs + $0.5 \times 10^7$ whole bone marrow cells, BMT). Peripheral blood samples were analyzed weekly, up to 28 days post-transplantation, and analyzed by flow cytometry to quantify the total donor-derived ($CD45.2^+$) fraction and the NP-derived donor fraction ($CD45.2^+EGFP^+$) of all mature $Ly6G^+$ neutrophils.

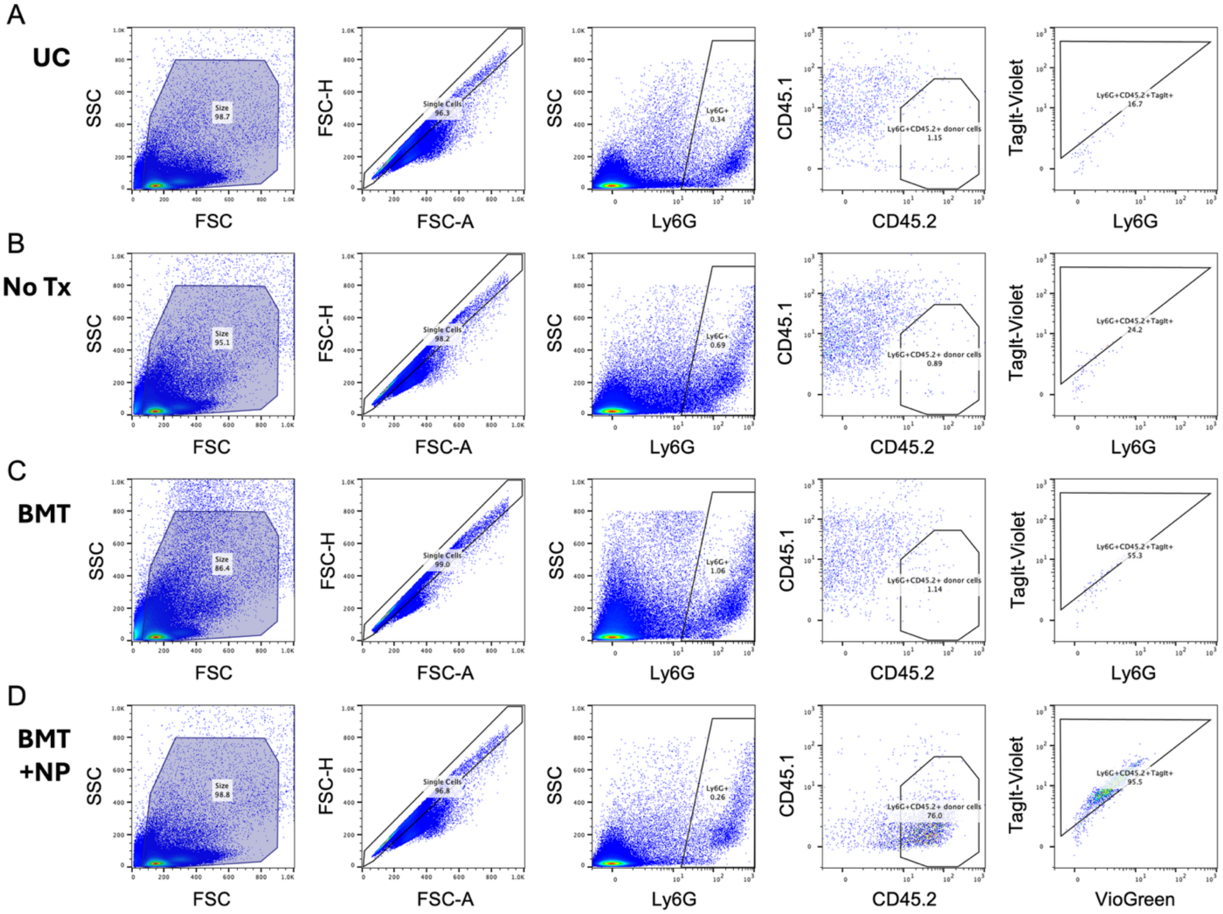


**Supplemental Figure 5. Donor-derived neutrophil gating strategy for analysis of BALF of mice 1 day post-infection.** Representative FACS plots of BALF samples 1 day post infection showing the gating strategy to identify donor neutrophils derived from BMT grafts ($Ly6G^{+}CD45.2^{+}TagIt^{-}$) and TagIt-Violet dyed NP grafts ($Ly6G^{+}CD45.2^{+}TagIt^{+}$) in (A) unconditioned mice (UC), or busulfan-conditioned mice who received: (B) no transplant (No Tx), (C) BMT, or (D) BMT+NP (co-transplant). For each panel, the gating order is from left to right, with subsequent plots only including events from the prior indicated gate.

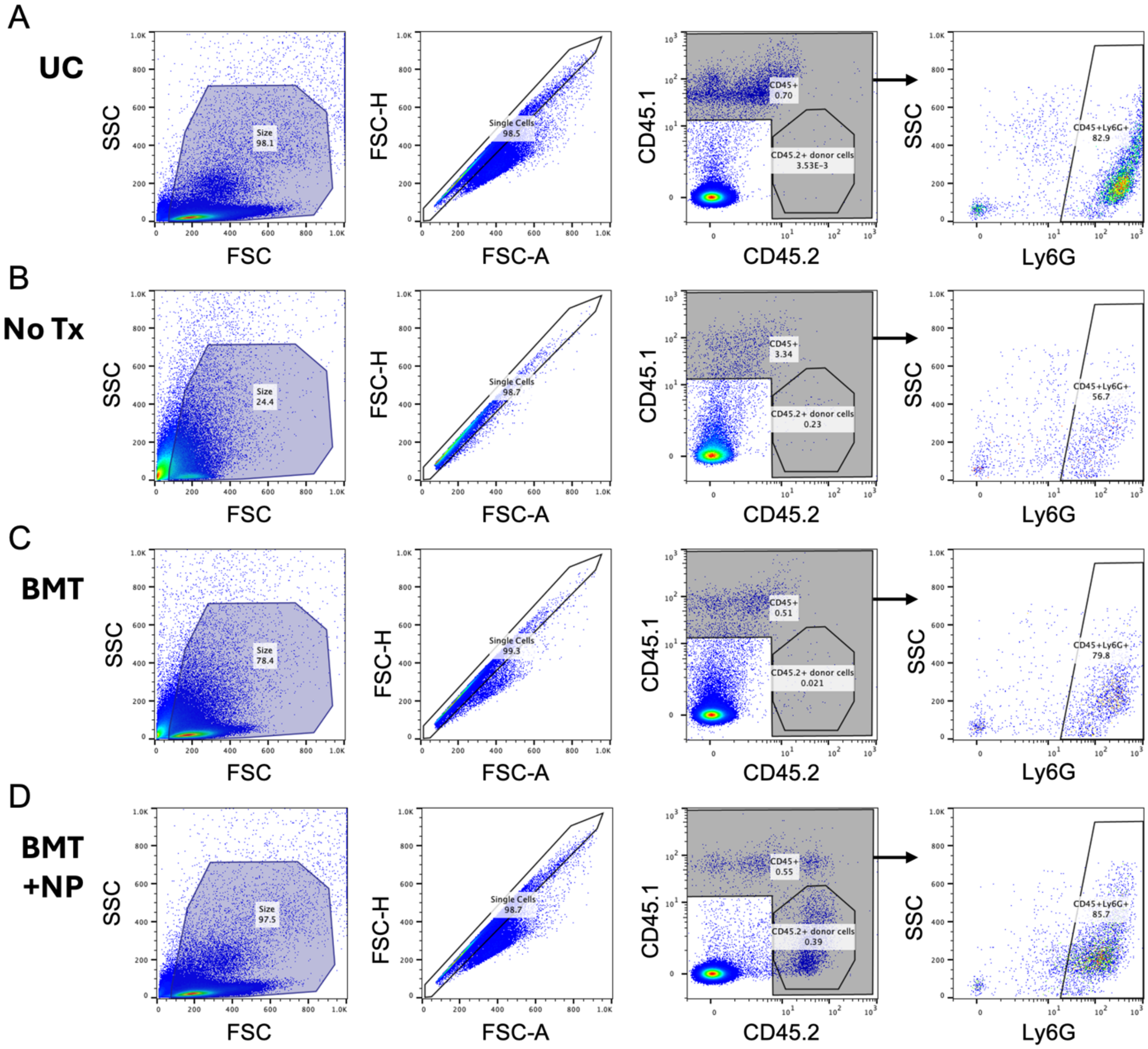


**Supplemental Figure 6. Total neutrophil gating strategy for analysis of BALF of mice 1 day post-infection.** Representative FACS plots of BALF samples 1 day post infection showing the gating strategy to identify neutrophils ($Ly6G^+$ cells) in (A) unconditioned mice (UC), or busulfan-conditioned mice who received: (B) no transplant (No Tx), (C) BMT, or (D) BMT+NP (co-transplant). For each panel, the gating order is from left to right, with subsequent plots only including events from the prior indicated gate.
